# Seasonal variation outweighs substrate effects on metazoan communities in and around a young offshore wind farm: two years of eDNA monitoring

**DOI:** 10.64898/2026.12.10.772289

**Authors:** Daniël van Berkel, Nienke Willemstein, Renate A. Olie, Reindert Nijland

## Abstract

Offshore wind farms (OWFs) are essential for the global renewable energy transition, leading to significant expansions of OWFs in Europe, including the Dutch North Sea. While OWFs pose risks for marine underwater life during construction, opportunities arise once the turbines and associated scour protection are installed. This study uses environmental DNA (eDNA) combined with a multi-marker approach to assess how metazoan communities in and around a recently installed Dutch OWF differ between substrates and develop over time. The primary (hard substrate) effects and secondary (bottom-rest) effects are assessed by monitoring two substrates (scour protection and sandy seabed) distributed over six locations, at four-month intervals, for two years. Inferred food webs are constructed using the detected invertebrate and vertebrate species composition. Species richness of both substrates was similar, however, over thirty species were uniquely detected on the scour protection. Species composition was primarily affected by sampling moment, followed by substrate. Food web parameters were comparable between substrates and across sampling moments. With the planned expansion of OWFs in the North Sea, continued and frequent (eDNA) monitoring is essential to gain insight in the long-term development of species composition on the scour protection of those turbines.

## Introduction

Global development and production of offshore wind energy has increased greatly over the last decade, and is predicted to continue to do so in the forthcoming decades [1]. In Europe alone, the North Seas Energy Cooperation plans on 300 GW of offshore wind production by 2050, compared to the 21 GW in place in 2025 [1]. One of the key offshore wind developers in Europe is the Netherlands, which currently provides 12.6% of European offshore wind energy [1]. While offshore wind farms (OWFs) are important for the transition from fossil fuel to renewable energy production, they impact marine life in several ways. Above water, OWFs cause bird- and bat collisions, while sound pollution during construction severely affects underwater life [2]. In addition, the installation of OWFs in the Dutch North Sea changes the local habitat, as the turbine foundations provide hard substrate in the water column and near the seabed. The turbines’ hard substrate are supplemented by scour protection; rocks and boulders placed on the seabed to prevent sand erosion [2,3]. As hard substrate is relatively rare in the Dutch North Sea, some benthic underwater life might benefit from OWFs once they are installed [4].

Opportunities for underwater communities in OWFs are observed on the hard substrate (primary effects) as well as on the sandy seabed within OWFs (secondary effects). The scour protection creates an artificial reef by providing settlement substrate for sessile animals (e.g. anemones, mussels and oysters) as well as a complex multidimensional habitat, where (juvenile) animals can hide from predators [5,6]. Animals growing on the scour protection change the structural complexity, which may increase species diversity and facilitate higher trophic levels [7]. Besides an increase in species diversity, metazoan biomass is found to be significantly higher on hard substrate compared to sandy seabed [8]. Next to the primary artificial reef effects, secondary effects from OWFs may benefit marine metazoan communities. Currently, bottom trawling fisheries are not allowed in Dutch OWFs, which provides opportunities for community development on the seabed within OWFs through bottom-rest. Species diversity can increase in areas where no (bottom-disturbing) fisheries take place, and benthic reef builders, such as *Sabellaria* spp. and *Lanice conchilega*, facilitate highly diverse biogenic reefs, but depend on an undisturbed seabed [9,10].

The primary and secondary effects of OWFs on underwater marine life have been studied in the Dutch North Sea, mainly using traditional methods. A monitoring scheme was established for the first two OWFs in the Dutch North Sea: Offshore Windpark Egmond aan Zee (OWEZ, commissioned 2007) and Princess Amalia Wind Farm (PAWF, commissioned 2008). The primary effects of hard substrate in these OWFs were monitored by visual identification of monopile scrape samples, rock collection from scour protection, and multi-mesh gillnets placed directly on the scour protection [11–13]. The species richness and biomass on the scour protection in both OWFs increased during the first six years, with large fluctuations between seasons [11,13,14]. In contrast to hard substrate monitoring, soft substrate monitoring of infauna was mainly done by visual identification of sand grabs and dredges, whereas the fish communities were assessed using bottom fisheries [15,16]. Some secondary effects were observed in OWEZ and PAWF, but they were often less distinct than primary effects, linked to temporal changes or even contradictory to expectations, leading to overall inconclusive results [17]. Follow-up studies of Dutch OWFs continued with visual identification of metazoan communities on the scour protection, often through manual scrape samples or ROVs [18,19], an approach followed by other countries adjacent to the North Sea [17,20–25]. Meta-analyses of North Sea OWF monitoring studies emphasized the observed importance of temporal variation in the species composition of the scour protection, identifying depth and season as main drivers of biodiversity [26].

The use of these traditional monitoring techniques (i.e. visual identification of species) yielded a thorough understanding of primary OWF effects, but required an extensive monitoring scheme with rather distinct methodologies, restricting direct community comparison between substrates and OWFs. Rock collection and gillnet approaches generally focus on either invertebrates or vertebrates, respectively, thereby excluding a significant part of the metazoan community from the diversity assessment. ROV surveys can identify both invertebrates and vertebrates, but species detection is generally limited to large (several cm) individuals and thus unable to identify small (e.g. planktonic) species. An alternative to traditional monitoring is species detection using environmental DNA (eDNA), which relies on a genetic signal in the water rather than visual identification [27]. As such, the method is not restricted to any substrate, allowing for direct comparison of species composition between scour protection and sandy seabed. Environmental DNA has been used to identify metazoan species communities in North Sea OWFs, but these studies either did not include temporal changes [28,29] or only studied elasmobranch/vertebrate communities [30,31] and neither studied the scour protection directly.

Most studies on the ecological effects of hard substrate in the North Sea describe species richness and several measures of species diversity (e.g. Shannon, Chao, Evenness, NMDS), which is sometimes supplemented by focus on a few dominant species [19,22,23], but only few quantify species interactions [32,33]. Species interactions can be of various origin, including co-occurrences or predator-prey interactions, and can be used to construct co-occurrence networks or food webs. Where food webs are traditionally build from stomach contents analyses or stable isotope analyses [25,32], they have recently been implemented in marine eDNA studies to quantify the resilience of a community or identify keystone, or topologically central, species [34,35]. As such, food webs can provide essential understanding of the primary reef effects from scour protection and the secondary effects of hard substrate and bottom rest in OWFs.

To assess the primary and secondary effects of scour protection on metazoan communities in a recently installed Dutch OWF, we used molecular methods to identify both invertebrates and vertebrates present around scour protection and sandy seabed locations within and outside the OWF. We assessed the species composition every four months, over the course of two years, to incorporate temporal changes. In addition, we identified indicator species for each sampling moment and substrate, determined topologically central taxa, and explored temporal changes in the inferred food webs of invertebrates and vertebrates.

## Methods

Water was collected in and near the offshore wind farm Hollandse Kust Noord (HKN, operated by CrossWind), located approximately 20 km from the coast near Camperduin, the Netherlands and operational since December 2023. Six locations were repeatedly monitored every four months in 2024 and 2025, starting in February 2024; the scour protection of three turbines in the central section of the OWF (Named: Turbine 1 – Turbine 3, placed in September 2022), one sandy seabed location inside the OWF (Named: Sand inside), one sandy seabed location 2 km outside the northwest border of the OWF (Named: Sand near) and one sandy seabed location 10 km from the OWF, towards the harbour in IJmuiden (Named: Sand outside) (Figure 1). The scour protection of all three turbines was treated with additional nature inclusive design measures; calcareous rock berms were added to the scour protection to promote biodiversity. Turbine 2 received double the amount of calcareous rock (two berms) compared to Turbine 1 and Turbine 3 (1 berm). Water was collected in three 2 L replicates at each location, approximately 1 m above the scour protection and sandy seabed using a 2.5 L Niskin bottle (KC Denmark A/S, Silkeborg, Denmark). Water collection at the turbines and at ‘Sand inside’ was performed at most 30 minutes from slack tide to minimize the effect of eDNA transport from other locations during collection with the Niskin bottle. All water samples were transferred from the Niskin bottle to 2 L Corning HDPE bottles (Corning, NY, USA), which were cleaned in a molecular lab prior to water collection using a 0.5% bleach solution for at least 15 minutes, followed by 30 minutes of UV radiation. Following water collection, as much water as possible (850-2000 mL, mean 1830 mL) was directly filtered over Sartorius 1.2 μm 47 mm diameter disk filters (Göttingen, Germany) using a Rocker MultiVac 600 Manifold with six Rocker MF 5a Magnetic Filter Holders and a Rocker 300 vacuum pump (Kaohsiung, Taiwan). The filter holders and beakers were cleaned prior to water collection using identical methods as the bottles, but had to be cleaned on board of the vessel due to the limited number of filter holders and beakers. The cleaning was performed with a 0.5% bleach solution, followed by rinsing with MilliQ water. To detect any contamination from on-board eDNA filtration, two field controls were collected at the end of each field day, which consisted of 1-2 L of MilliQ water that was used to rinse on-board equipment after the 0.5% a bleach bath. After filtration, eDNA filters were folded and submerged in 400 µL Zymo DNA/RNA Shield (Irvine, CA, USA) in a 2 mL screw cap tube, and kept at room temperature for transportation. Following transport, tubes were transferred to a -20 °C freezer for long term storage.

**Figure 1:**
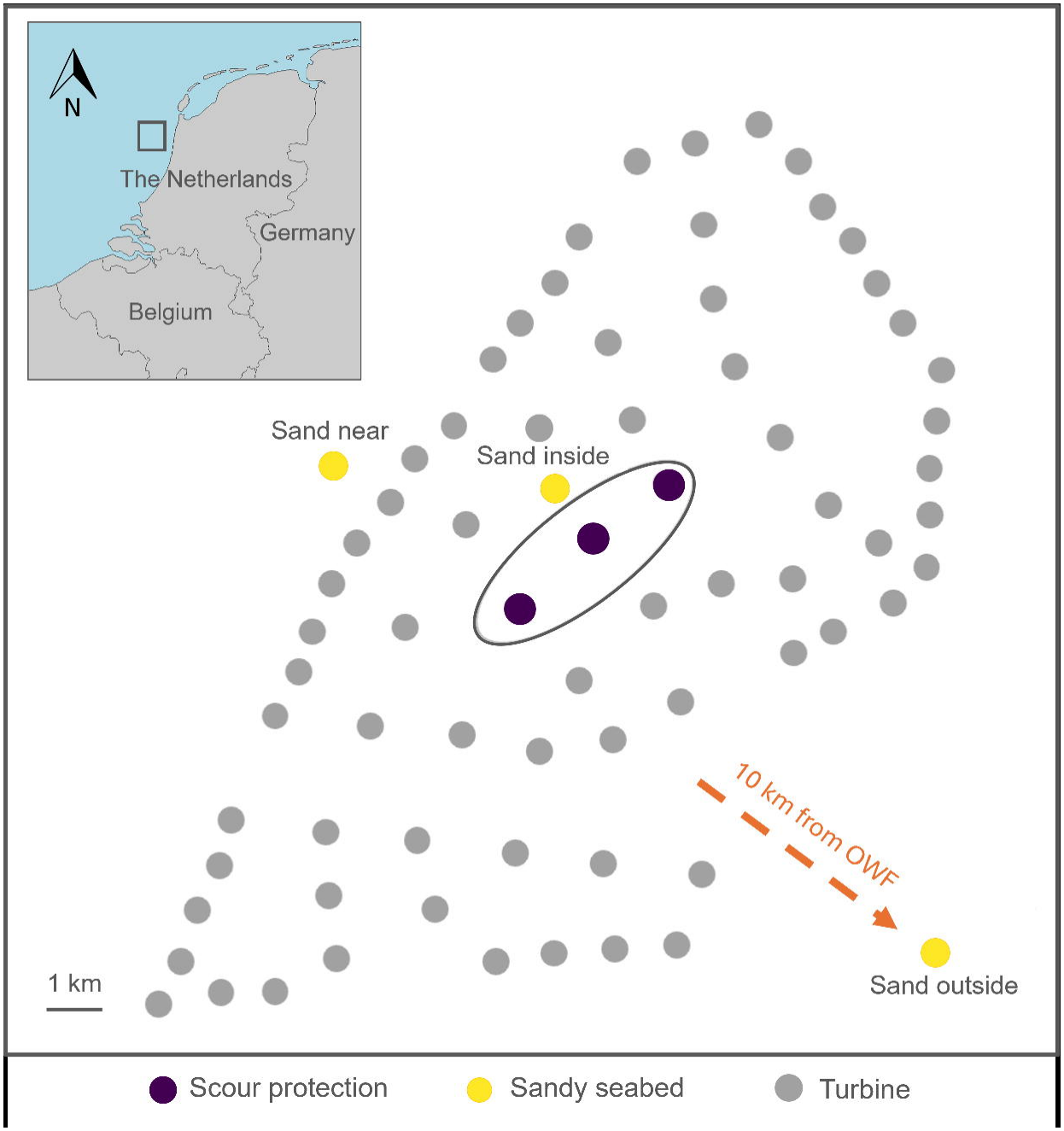
Map of the Dutch offshore wind farm Hollandse Kust Noord, including the six locations where eDNA samples were collected every four months for two years: scour protection of three turbines and three sandy seabed locations within, near and outside the offshore wind farm.

Environmental DNA was extracted from all filters using the Qiagen Gentra kit (Hilden, Germany) with some protocol modifications to facilitate eDNA isolation; proteinase K was added directly to the tubes containing the filters, after which these were incubated for at least 1 hour at 56 °C at 600 rpm to lyse any tissue. A negative DNA control sample was included in this step, consisting of 400 µL DNA/RNA Shield. Following tissue lysis, all supernatant was transferred to a new tube, after which Protein Precipitation buffer and isopropanol volumes were adjusted to appropriate ratios. DNA was eluted in 40 μL Hydration Solution to increase DNA concentrations, after which DNA quantity and quality were assessed using a DeNovix DS-11 fluorometer (Wilmington, DE, USA).

Each DNA isolation was amplified using three primer sets to amplify various mitochondrial regions and target different metazoan groups. The Leray COI (cytochrome oxidase subunit I) primer set was used to target invertebrates as well as vertebrates [36,37], whereas the MiFish (partial 12S rRNA) and 2kb (partial 12S-16S rRNA) primer sets were used solely to target vertebrates [38,39]. Tagged primers were used for all three primer sets, where a unique 9 or 13 bp tag was included in the forward and reverse primer in first round PCR, thereby omitting a second round barcoding PCR and reducing tag jumping [40]. Due to resource limitations, tagged primers were not available for the COI and 2kb primer sets until the sample collection in October 2024. Therefore, the sample collections of February and June 2024 followed the Oxford Nanopore Technologies barcoding protocol (ONT EXP-PBC096) for COI and 2kb, where primers included an ONT barcoding tail, which eased second round barcoding PCR. Starting at the October 2024 sample collection, tagged primers were available for COI and 2kb, which included 9 bp tags. The annealing section of the COI primer set consisted of the following forward and reverse primers, respectively: GGWACWGGWTGAACWGTWTAYCCYCC & TANACYTCNGGRTGNCCRAARAAYCA, the annealing section of the MiFish primer set consisted of the following forward and reverse primer, respectively: GTYGGTAAAWCTCGTGCCAGC & ATAGTGGGGTATCTAATCCYAGTTTG and the annealing section of the 2kb primer set consisted of the following forward and reverse primers, respectively: GGATTAGATACCCYACTATGY & GATTGCGCTGTTATCCCTRG. Each DNA isolation was amplified with triplicate PCR reactions, where each reaction consisted of 5 μL Thermo Scientific Phire Tissue Direct Mastermix (Waltham, MA, USA), 0.2 μL primer mix (10 μM forward + reverse), 0.1-1.0 μL DNA template (depending on PCR success) and 3.8-4.7 μL nuclease-free water for a total volume of 10 μL. Three negative PCR controls were included in each PCR, where the DNA template was substituted for nuclease-free water. The PCRs were performed in a Bio-Rad T100 (Hercules, CA, USA) where each primer set had a specific PCR program; initial denaturation for 3 minutes at 98 °C, followed by 35 cycles of 10 seconds at 98 °C, 10 seconds at 55/59/57 °C (COI/MiFish/2kb), then 10/40 seconds at 72 °C (COI&MiFish/2kb) and lastly, a final elongation for 3 minutes at 72 °C. The success of each PCR reaction was assessed by loading a 1.5 μL subsample on a 1% agarose gel and subsequent visualisation using the BioRad GelDoc XR (Hercules, CA, USA). For successful PCR reactions with tagged primers, 5 µL of each PCR replicate was pooled for each eDNA sample, after which samples were pooled for each primer set based on average brightness on gel (3 μL for the brightest bands, 12 μL for the weakest bands). For PCR reactions with the ONT barcoding tails, successful PCR replicates were pooled according to their brightness on gel (0.1 μL for the brightest bands, 0.5 μL for the weakest bands), after which a second round barcoding PCR was initiated using ONT barcodes, according to EXP-PBC096 protocol (COI&2kb, February and June 2024). The barcoding PCR was assessed in the same fashion as the first round PCR product, after which barcoded PCR products were pooled equimolarly for each primer set according to their brightness on gel (1 μL for the brightest bands, 4 μL for the weakest bands). Field-, DNA, PCR and barcoding PCR controls were included by pooling 1 μL of each replicate. After pooling of PCR replicates within each primer set, the DNA concentration of each pool was assessed using an Invitrogen Qubit 2.0 fluorometer (Waltham, MA, USA). Primer sets were then pooled in equimolar ratios based on DNA concentrations and amplicon length. Library preparations (end-prep and adapter ligation) were performed according to the ONT SQK-LSK114 protocol and sequencing was performed on an ONT R10.4.1 MinION flow cell using an ONT Mk1C or Mk1D device.

Following sequencing, raw sequencing data (.pod5 files) were basecalled to the highest accuracy using the dna_r10.4.1_e8.2_400bps_sup@v4.3.0 model in dorado 1.3.0 with a minimum q-score of 10. Sequences amplified with ONT barcodes were demultiplexed using dorado 1.3.0 with the following settings: ./dorado demux Dorado_basecalled.bam --kit-name EXP-PBC096 --no-trim --emit-fastq --barcode-both-ends --output-dir /output_folder/. Tagged primers were also demultiplexed using dorado 1.3.0 using the following settings: ./dorado demux Dorado_basecalled.bam --kit-name custom_tags --emit-fastq --no-trim --barcode-sequences Sequences_custom_tags.fa --barcode-arrangement Dorado_arrangement_custom_tags.toml --output-dir /output_folder/. The custom files are available on https://doi.org/10.5281/zenodo.24979883. The demultiplexed reads were identified to species level using decona 1.4 (https://github.com/saskia-oosterbroek/decona), which combines primer trimming, clustering, polishing and species identification using BLAST. The BLAST function used the core_nt database downloaded on 19-03-2026 and the flag ‘--taxid 33208’ was used to only include metazoans. The decona command used for COI was: decona -i /input_folder/ -T 28 -f -q 10 -l 300 -m 320 -c 0.97 -n 10 -r -o 1 -R 500 -k 6 -M -g

“GGWACWGGWTGAACWGTWTAYCCYCC;max_error_rate=0.1;min_overlap=20…TGRTTYTTYGGNCAYCCNGARGTNTA;max_error_rate=0.1;min_overlap=22” -b /BLAST_database/core_nt, the decona command for MiFish was: decona -i /input_folder / -T 28 -f -q 10 -l 150 -m 240 -c 0.97 -n 10 -r -o 1 -R 500 -k 6 -M -g

“GTYGGTAAAWCTCGTGCCAGC;max_error_rate=0.1;min_overlap=17…CAAACTRGGATTAGATACCCCACTAT;max_error_rate=0.1;min_overlap=21” -b /BLAST_database/core_nt and the decona command for 2kb was: decona -i /input_folder/ -T 28 -f -q 10 -l 1800 -m 2350 -c 0.98 -n 10 -r -o 1 -R 500 -k 6 -M -g

“GGATTAGATACCCYACTATGY;max_error_rate=0.1;min_overlap=17…CYAGGGATAACAGCGCAATC;max_error_rate=0.1;min_overlap=17” -b /BLAST_database/core_nt. Subsequent filtering steps and data manipulation was performed with R 4.5.1 and R 4.6.1 in Rstudio 2026.04.0 [41], using the *dplyr*, *reshape2*, *tidyr* and *stringr* packages [42–45]. Sequences were kept if the percentage identity was at least 99% and the alignment length was at least 80% of the expected amplicon length. Then, potential contamination was removed from the dataset using the *decontam* and *microdecon* packages, where (relative) reads counts of eDNA samples were adjusted based on (relative) reads counts in the negative field, DNA and PCR controls [46,47]. In addition, species that were only present in negative controls, all terrestrial animals and all birds were removed from the dataset altogether. Following the decontamination script, species detections were only kept in a certain barcode if they had contributed at least 1% to the total read count of that barcode, or were observed in at least two PCR replicates and contributed at least 0.1% to the total read count of those PCR replicates.

Taxonomic information of all species detections in the filtered dataset was gathered using the *classification* function from *taxize* [48]. In case a certain identification was made to genus level using COI or MiFish (e.g. *Pleuronectes* sp.) and the 2kb primer set detected only a single species of that genus (e.g. *Pleuronectes platessa*), the species name was adjusted to represent the species level detection. Similarly, when a detection was made to genus level (e.g. *Limanda* sp.) due to genetic similarity between species (e.g. *Limanda aspera* and *Limanda limanda*), the detection was adjusted to species level based on observations present on the Global Biodiversity Information Facility (GBIF). Species detections were then grouped per sampling moment, sampling location and primer set, and read counts were Hellinger transformed (square root of relative read count) using *vegan* to visualize the wide range of read counts in rarefaction curves [49]. A graph of species richness over time for each primer set, sampling moment and substrate was made using *ggplot2* [50]. Significant differences in species richness between sampling moments and substrates were identified using *stats*’ Kruskal-Wallis test followed by *FSA*’s Dunn’s post-hoc test [41,51]. Then, read counts were transformed to presence/absence, and all subsequent analyses were based on this dataset. Unique species for each substrate and primer set were visualized using DeepVenn [52]. Indicator species for each sampling moment and substrate were determined with *indicspecies*, which uses an occurrence matrix and an indicative parameter (e.g. sampling moment or substrate), using a threshold of *p* ≤ 0.05 [53]. A graph of species richness for each sampling moment, substrate and primer set was made using *ggplot2* [50]. Effects of sampling moment, sampling location and substrate on species composition were assessed using CAP analyses and PERMANOVA tests based on Jaccard distance, using *vegan*, *phyloseq* and *ggplot2* [49,50,54]. To focus on the benthic species composition in the CAP and PERMANOVA analyses, these tests were based on a subset which excluded holoplanktonic species (Aphragmophora, Calanoida, Cyclopoida, Diplostraca, Harpacticoida, Lobata, Poecilostomatoida) pelagic fish (Clupeiformes, Scombriformes) and marine mammals (Artiodactyla, Carnivora). The complete datasets from multiple primer sets were then merged, after which inferred food webs of each sampling moment and substrate were constructed using *cheddar* based on three datasets of predator-prey interactions observed in the North Sea, as well as the *rglobi* database and the *fooditems* function from the *rfishbase* package, using *fishbase* and *sealifebase* as database [33,55–59]. The food web indicators Connectance Index (ratio of realized links and possible links) and Neighbour Connectivity (average number of links per node) were determined based on the TROPHII script and visualised using *ggplot2* [34,50]. Species were identified as topologically central taxa based on the TROPHII definition of a keystone species; its’ removal from the food web had to reduce the number of trophic chains by at least 80% [34]. Significant effects of sampling moment, substrate and location on food web indicators were calculated using a Kruskal-Wallis test, followed by a Dunn post-hoc test. All scripts used for data manipulation and visualization are available on https://doi.org/10.5281/zenodo.24979883.

## Results

Due to adverse weather conditions during the October 2024 survey, only Turbine 2 and Turbine 3 could be surveyed for this sampling moment, and as such, no sandy seabed samples were collected during this survey. Due to vessel availability, the 2025 February survey was delayed until March 2025 and departed from a harbour ca. 60 km north of the original departure location. This resulted in time- and logistical constraints, upon which the ‘Sand outside’ of this survey was taken ca. 32 km north of the original ‘Sand outside’ (Supplementary Table S1 for detailed sampling information). The resulting sample was treated the same as other ‘Sand outside’ since the substrate composition and distance from the coast are highly similar between locations. Where MiFish and COI amplification was generally successful, 2kb amplification was inconsistent and failed for most PCR reactions, regardless of DNA input quantities. Therefore, the 2kb dataset was only used to improve species detection from genus or family level identification to species level identification, and not taken forward into any additional data analyses.

The total read count for all eDNA samples after basecalling and demultiplexing was 67,978,731, of which 24,774,628 were COI reads and 38,227,077 were MiFish reads. The number of reads demultiplexed per barcode (*n =* 648, excluding field/DNA/PCR controls) was 54,346 ± 98,256 (median ± IQR) for COI and 63,731 ± 157,841 (median ± IQR) for MiFish. Following decona, 25,265,292 reads remained for the total dataset (37.2%), of which 19,662,801 for COI (79.4%) and 5,198,962 for MiFish (13.6%). The read count per barcode after decona (barcodes with read count > 0, *n* = 541) was 45,823 ± 21,374 (median ± IQR) for COI and 13,931 ± 21,739 (median ± IQR) for MiFish. Following additional filtering steps, 12,126,555 (17.8%) reads remained; 8,325,876 for COI (33.6%) and 3,516,546 (9.2%) for MiFish. Read count per barcode was 45,895 ± 83,205 (median ± IQR) for COI and 15,298 ± 22,150 (median ± IQR) for MiFish. Rarefaction curves for each location, sampling moment and primer set showed a clear asymptote, indicating that sequencing depth was sufficient across sequencing runs. All raw sequencing data can be accessed on https://www.ebi.ac.uk/ena/browser/view/ERP204063.

The total number of species detected was 137, of which 104 were detected on the scour protection and 103 on sandy seabed (Figure 2) (Supplementary Table S2). Four species were detected with COI as well as MiFish: *Ammodytes marinus* (Raitt’s sand eel), *Asterias rubens* (common starfish), *Limanda limanda* (common dab) and *Sprattus sprattus* (European sprat). In total, 34 species were uniquely detected on the scour protection, likewise to the 33 species uniquely detected on the sandy seabed. The ratio of overlapping species was similar across primer sets; a total of 38 and 33 species were detected on both substrates for COI and MiFish, respectively. For both primer sets, 18 species were uniquely detected around the scour protection and 17 species uniquely detected on sandy seabed (Figure 2). Some notable species detected uniquely on scour protection were: *Alcyonium digitatum* (dead man’s fingers), *Jassa herdmani*, *Metridium senile* (plumose anemone), *Parasagitta setosa* (coastal arrow worm) and *Taurulus bubalis* (long-spined bullhead). Notable species uniquely detected on sandy seabed were *Anguilla anguilla* (European eel), *Loligo vulgaris* (European squid) and *Sabellaria spinulosa* (Ross worm), although these were all detected only once. Three species were identified as indicator species for either substrate: *Parasagitta setosa* and *Taurulus bubalis* for scour protection and *Phocoena phocoena* (harbour porpoise) for sandy seabed. A total of 37 species were identified as indicator species for one or more sampling moments (Supplementary Table S3). Some indicator species followed a seasonal pattern, e.g. *Echinocardium cordatum* (sea potato; June 2024, March and June 2025), *Parasagitta setosa* (October 2024 and 2025) and *Sprattus sprattus* (February 2024, March 2025, and June 2024 and 2025). Species richness at both substrates showed a clear increase over time for the COI primer set, but not for the MiFish primer set (Figure 3). Species richness observed at the scour protection and sandy seabed was generally similar at each sampling moment, but varied over time. The highest species richness within a single primer set was observed at ‘Sand inside’ in February 2024 using MiFish (*n* = 27), where the lowest observed species richness was observed at the same location using MiFish in October 2025 (*n* = 1). For COI, the species richness was significantly lower in June 2024 compared to all three sampling moments in 2025 (March: *p* = 0.0188, June: *p* = 0.0003 and October: *p* = 0.0135), similar to the species richness being significantly lower in February 2024 compared to June 2025 (*p* = 0.0199). For MiFish, the species richness was significantly higher in February 2024 compared to March 2025 (*p* = 0.0351).

**Figure 2:**
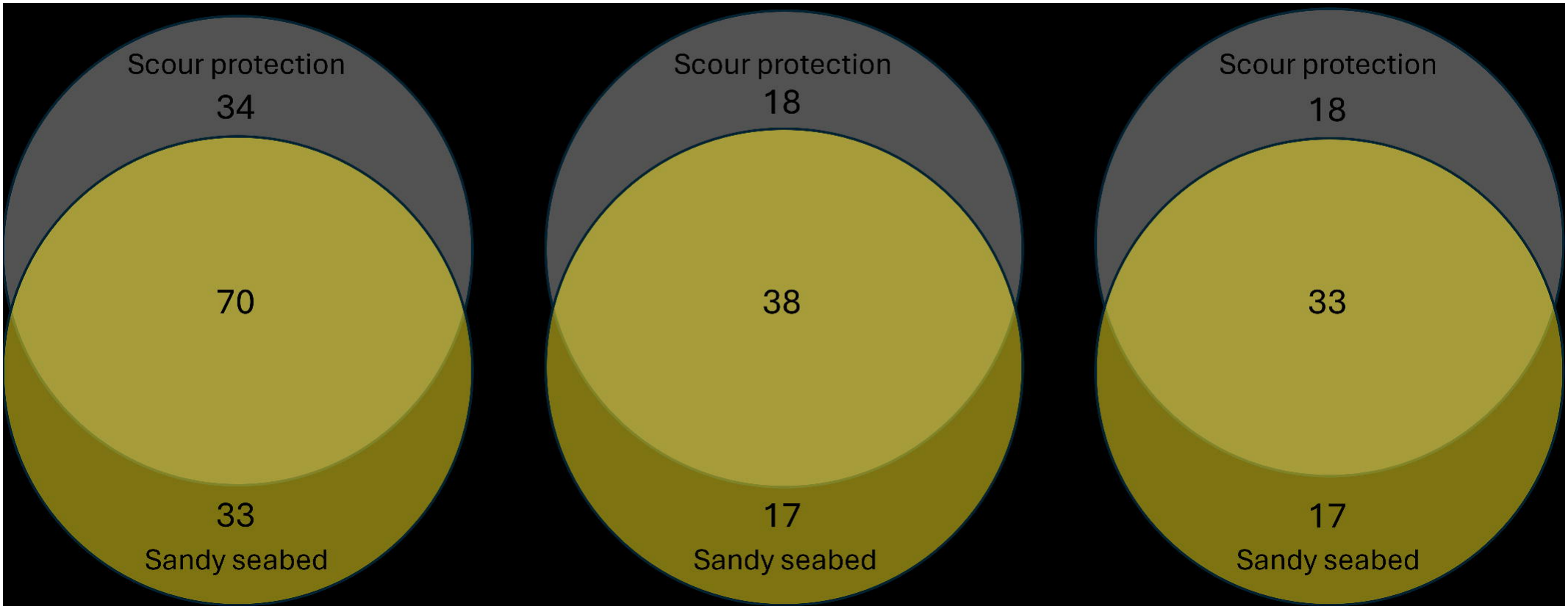
Venn diagrams of species detected in the offshore wind farm Hollandse Kust Noord, either on the scour protection of one of three turbines, on one of three sandy seabed locations (within, near and outside the offshore wind farm) or on both substrates. The diagram describes A) all species detected, B) species detected with the COI marker and C) species detected with the MiFish marker.

**Figure 3:**
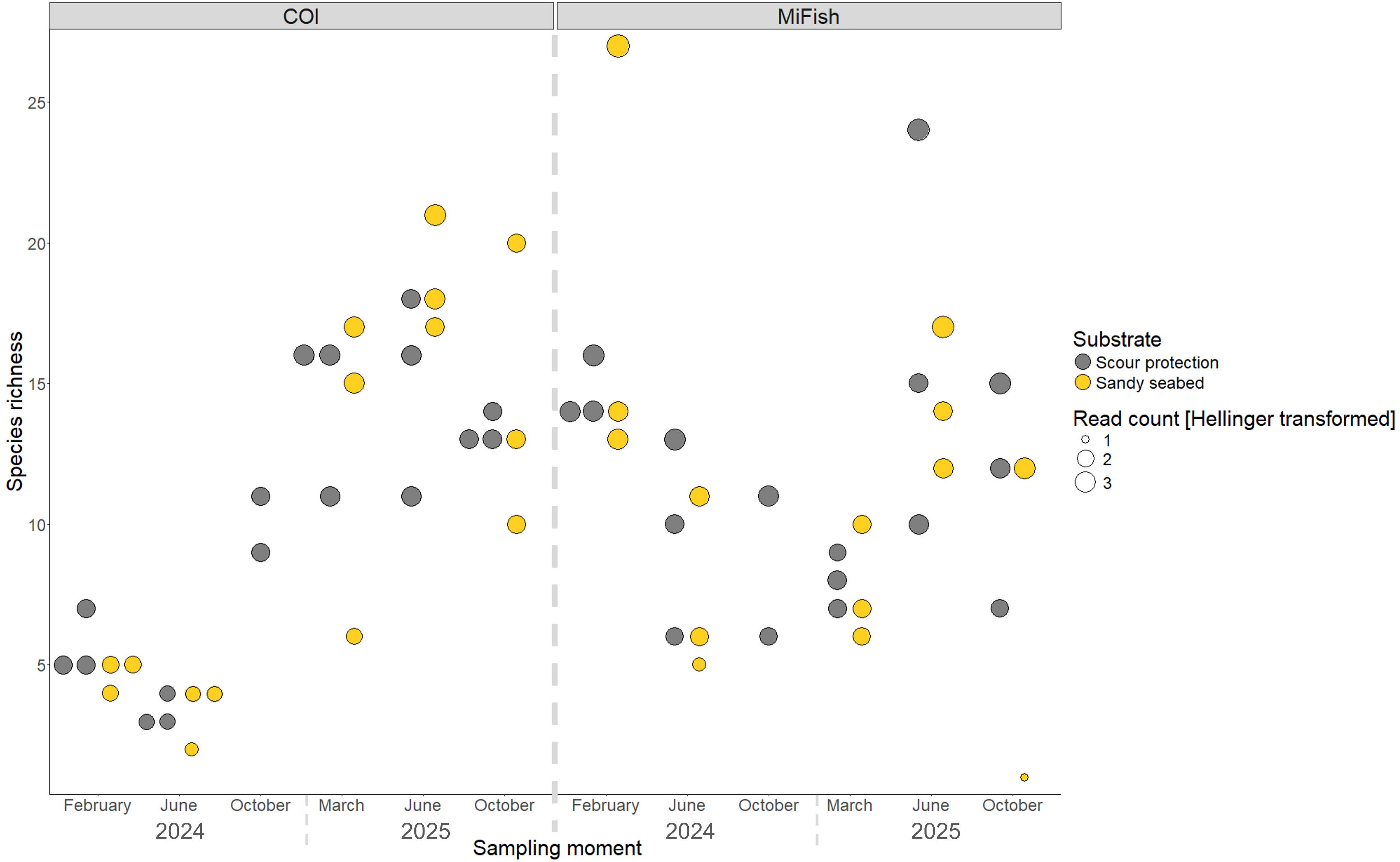
Species richness detected on the scour protection and sandy seabed locations in the offshore wind farm Hollandse Kust Noord during two years of sampling with either the COI marker or the MiFish marker.

The CAP analyses of each primer set and the sampling moment, location and substrate showed that the sampling moment had the biggest influence on benthic species composition (Figure 4). Using substrate as defining parameter, samples were separated on one axis, but some clustering of sampling moment was still visible. Sampling moment was found to have a significant effect on species composition (PERMANOVA; COI: df = 5, R^2^ = 0.48992, F = 4.8025, *p* = 0.0001; MiFish: df = 5, R^2^ = 0.33371, F = 2.4041, *p* = 0.0001). When combined with sampling moment, substrate also had a significant effect on species composition in the MiFish dataset (PERMANOVA; df = 1, R^2^ = 0.04387, F = 1.6118, *p* = 0.0427).

**Figure 4:**
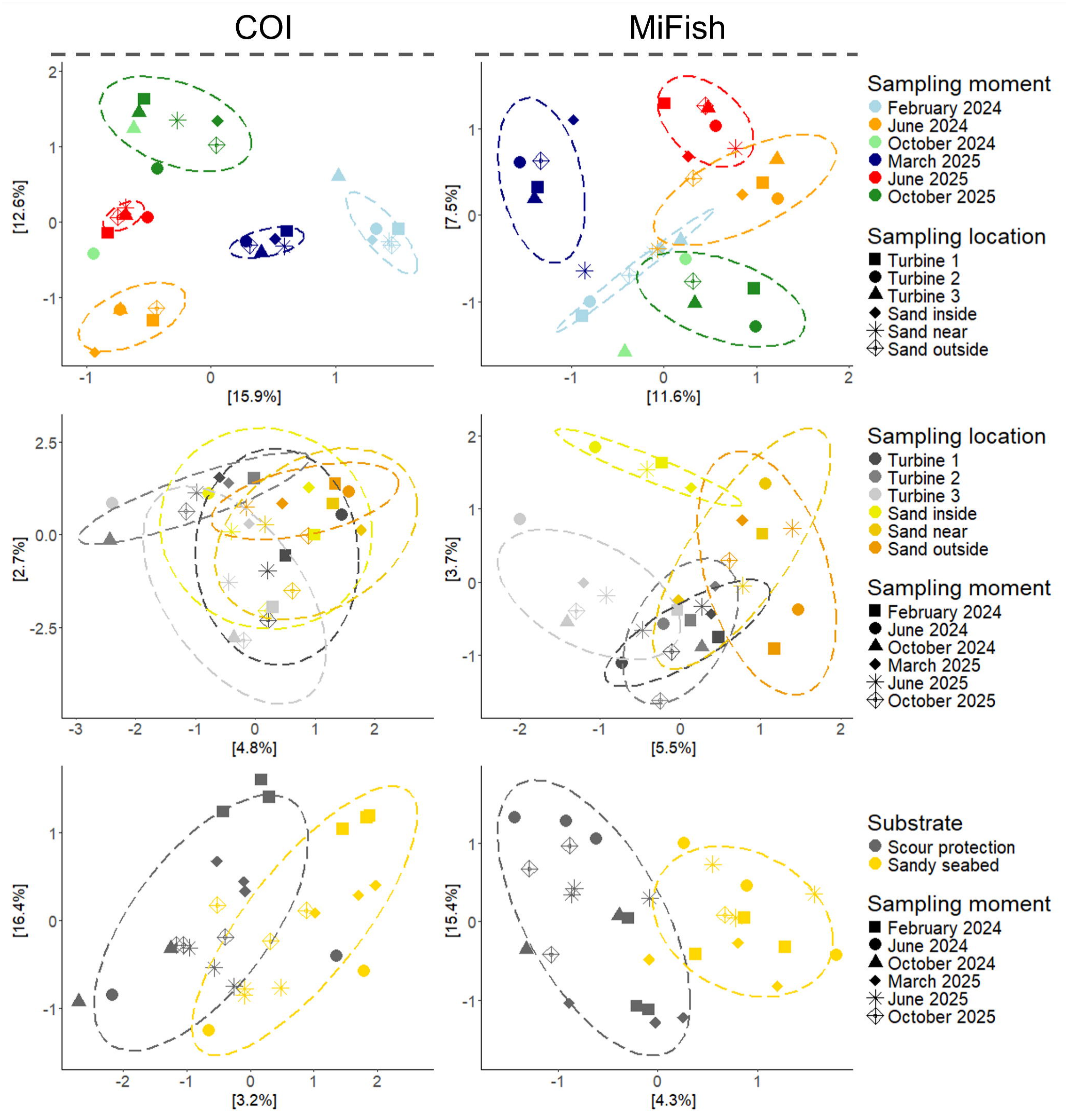
CAP analyses of species composition in the offshore wind farm Hollandse Kust Noord for two mitochondrial markers (COI and MiFish) across six sampling moments and six locations. The ellipses indicate a 95% confidence interval. The indicative variable in the CAP analysis is at the top of each legend.

Constructed food webs showed high variance over time in both substrates (Figure 5). The number of nodes varied between *n* = 9 (Turbine 3 and ‘Sand inside’, June 2024) and *n* = 42 (Turbine 3, June 2025), whereas the number of links varied between *n* = 1 (‘Sand near’, October 2025) and *n* = 127 (Turbine 3, June 2025). As the only link in ‘Sand near’, October 2025 was cannibalistic (self-linking), no trophic level could be determined, and the subset was thus removed from the dataset. The observed Connectance Index was between 0.0450 (Turbine 3, October 2025) and 0.2539 (Turbine 2, June 2024), and similar between scour protection and sandy seabed for all sampling moments (Figure 6A). The Neighbour Connectivity was between 0.6429 (‘Sand inside’, October 2025) and 4.063 (Turbine 2, June 2024), and also similar between scour protection and sandy seabed (Figure 6B). No significant difference of Connectance Index or Neighbour Connectivity was observed across sampling moments for each substrate. The Connectance index and Neighbour Connectivity were on average higher in 2024 than in 2025 for all sampling locations, but no significant difference was observed for either metric over time within substrates (Figure 6D, 6E). The total number of nodes was similar between scour protection and sandy seabed for all sampling moments (Figure 6C) and similar between sampling locations in both years, although the average number of nodes was higher in 2025 than 2024 for all locations (Figure 6F). A total of 12 topologically central taxa were identified using the TROPHII script (Table 1). The two most commonly identified topologically central species were *Limanda limanda* (common dab) and *Merlangius merlangus* (whiting), which were identified six and nine times as topologically central species on scour protection, and six and five times on sandy seabed, respectively.

**Figure 5:**
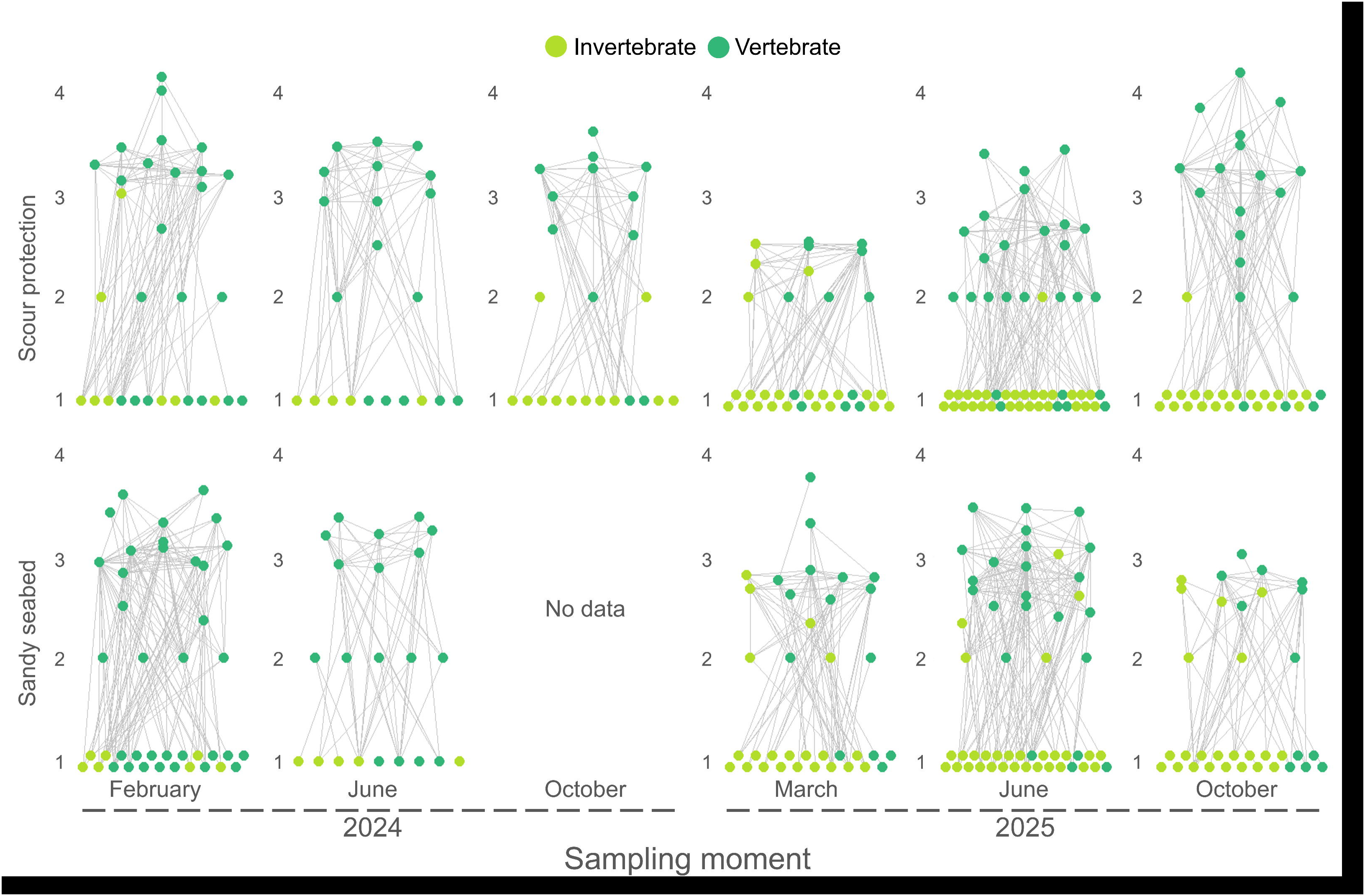
Food webs reconstructed from the species composition observed in the offshore wind farm Hollandse Kust Noord, including estimated trophic levels, across six sampling moments (every four months for two years) and two substrates divided by six locations: scour protection from three turbines and three sandy seabed locations within, near and outside the offshore wind farm.

**Figure 6:**
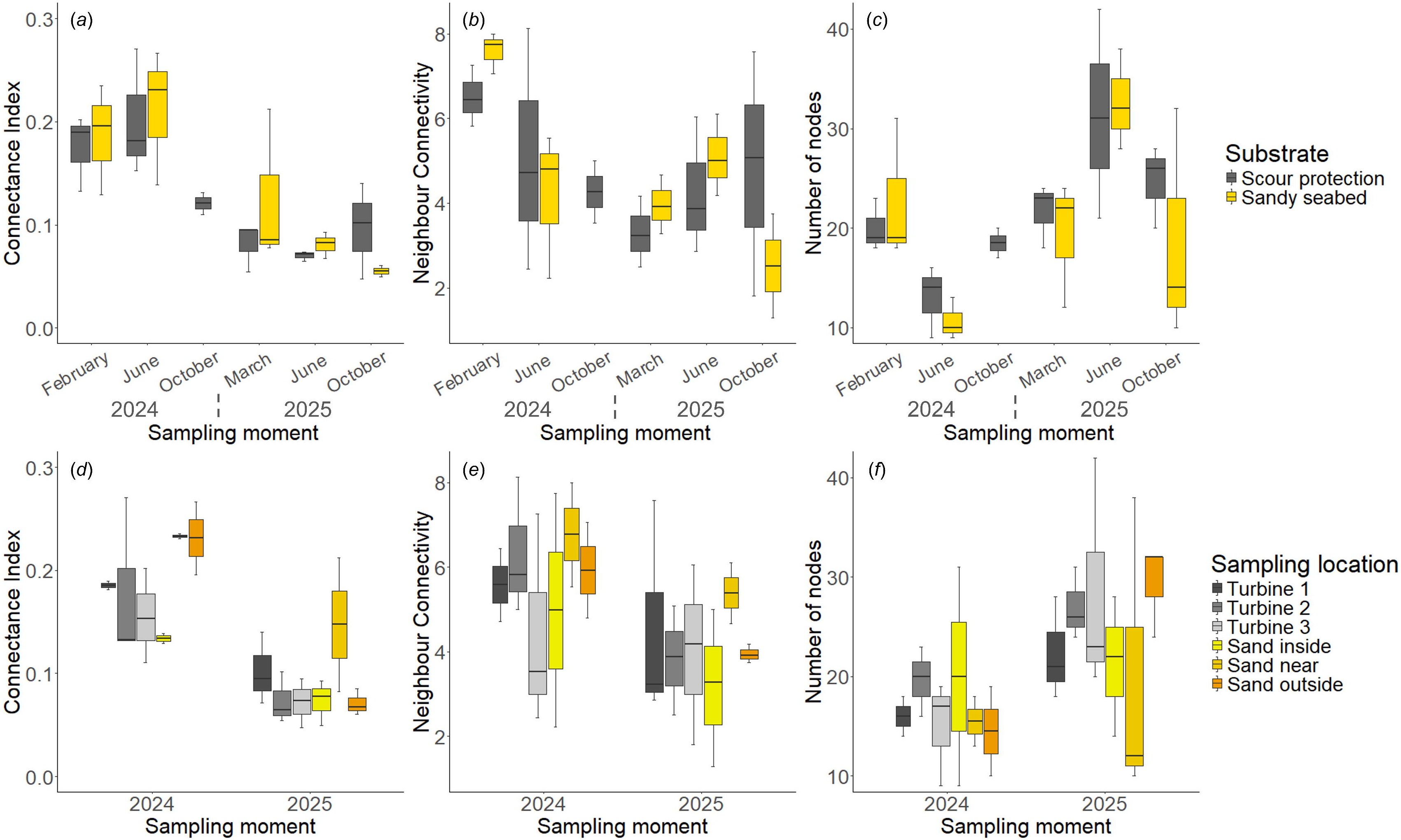
Connectance index (A & D), Neighbour Connectivity (B & E) and Species richness (C & F) observed at the offshore wind farm Hollandse Kust Noord across six sampling moments and two substrates (A, B & C) and six locations during two years (D, E & F).

**Table 1.** Topologically central species identified at six locations in the offshore wind farm Hollandse Kust Noord: scour protection of three turbines, and three sandy seabed locations within, near, and outside the wind farm.

|  | **Overall** | **Scour protection** | **Sandy seabed** | **Turbine 1** | **Turbine 2** | **Turbine 3** | **Sand inside** | **Sand near** | **Sand outside** |
|---|---|---|---|---|---|---|---|---|---|
| ***Clupea harengus*** | 8 | 4 | 4 |  | 1 | 3 | 2 | 1 | 1 |
| ***Conger conger*** | 1 | 1 |  |  |  | 1 |  |  |  |
| ***Limanda limanda*** | 12 | 6 | 6 | 1 | 2 | 3 | 2 | 1 | 3 |
| ***Merlangius merlangus*** | 14 | 9 | 5 | 2 | 3 | 4 | 1 | 2 | 2 |
| ***Molva molva*** | 1 |  | 1 |  |  |  | 1 |  |  |
| ***Phoca vitulina*** | 1 | 1 |  |  | 1 |  |  |  |  |
| ***Phocoena phocoena*** | 6 | 1 | 5 |  | 1 |  | 1 | 2 | 2 |
| ***Pleuronectes platessa*** | 7 | 3 | 4 |  | 1 | 2 | 2 | 1 | 1 |
| ***Scomber scombrus*** | 6 | 5 | 1 |  | 3 | 2 |  | 1 |  |
| ***Trachurus trachurus*** | 4 | 3 | 1 | 3 |  |  |  |  | 1 |
| ***Trisopterus luscus*** | 1 |  | 1 |  |  |  |  |  | 1 |
| ***Trisopterus minutus*** | 1 |  | 1 |  |  |  |  |  | 1 |
| **No topologically central species** | 5 | 2 | 3 | 1 |  | 1 | 2 | 1 |  |

## Discussion

Approximately half of all species detected during the two-year monitoring period were detected at least once on both the scour protection as well as the sandy seabed, with the other half evenly divided being uniquely detected on either substrate. A substantial number of species was repeatedly and exclusively detected near the scour protection, emphasizing the spatial detection sensitivity of eDNA collection in marine waters, despite water movement (e.g. tides/currents). Several characteristic hard substrate species were exclusively detected on the scour protection, including *Alcyonium digitatum*, *Jassa herdmani*, *Metridium senile* and *Taurulus bubalis*. Their presence on the scour protection overlaps with monitoring of other OWFs in the Dutch and Belgian North Sea, where *M. senile* was found to be especially abundant on scour protection [11,13,18]. *Alcyonium digitatum* and *Jassa herdmani* were only detected from the March 2025 survey onwards, while *Metridium senile* was only detected in the October 2025 survey. Their first detection 2-3 years after the scour protection placement follows the succession stages described for OWF structures, where the intermediate stage (3-5 years after placement) includes various suspension feeding invertebrates, including *Jassa* spp. And *M. senile* [5]. In contrast to these invertebrates, *Taurulus bubalis* was present from the first survey, and detected at each turbine across two years, showing rapid initial colonisation. The species could have originated from the coastline (ca. 20 km), nearby shipwrecks or from one of the neighbouring OWFs (OWEZ or PAWF, ca 10 km), where it had been observed during the first two years of commissioning [14]. *Taurulus bubalis* was also one of the two species detected as indicator species for hard substrate, the other being *Parasagitta setosa*. Where *T. bubalis* is known as hard substrate species, *P. setosa* is a marine arrow worm described as a planktonic and neritic species. Following consultation of experts (D. van Oevelen, NIOZ and L. van Walraven, Rijkswaterstaat), the reason for the repeated and exclusive detection of this species near the scour protection remains unknown. The only indicator species detected for sandy seabed was *Phocoena phocoena*, which was almost exclusively detected on sandy seabed locations. These findings are in line with visual observations and passive acoustic monitoring of *P. phocoena* in Dutch OWFs, showing that the species avoids turbines in close range, but might be attracted to OWFs as a whole [60,61].

Species richness within the COI dataset increased over time for scour protection, which was expected due to ecological development into the species-rich intermediate stage (3-5 years old) [5]. However, the species richness on the sandy seabed increased during the same timeframe and at the same rate. The observed species richness in the COI dataset was significantly lower in the first two surveys (February and June 2024), which was not observed in the MiFish dataset. For the first two surveys, a different pooling and indexing strategy was used for COI; pooling of PCR replicates was done before indexing (ONT barcoding) was performed, which has been shown to reduce observed diversity [62]. As the MiFish methodology remained the same across two years and the observed overall diversity increase was only found in COI, we believe that the lower species richness in February and June 2024 is of methodological origin. Based on the other sampling moments and the species richness observed in the MiFish dataset, we conclude that species richness did not increase over time for scour protection, nor for sandy seabed.

Close to 40 species were detected as indicator species for one or more sampling moments, all indicating a high degree of correlation between species presence and one or more sampling moments. While the majority of indicator species were only indicative of a single sampling moment, some followed a yearly cycle, e.g. *Echinocardium cordatum*, *Parasagitta setosa* and *Sprattus sprattus*. Yearly cycles could be related to seasonal migrations or reproductive activity, which have been previously detected in fish using eDNA [63]. *Echinocardium cordatum* was indicative for June of both years, which overlaps with its spawning cycle in spring/early summer in the North Sea [64]. As for *P. setosa*, its exact reproduction cycle in the (Dutch) North Sea is unknown. However, it’s occurrence in October overlaps with its peak of abundance observed in the Celtic Sea and Black Sea, during the second half of the year [65,66]. *S. sprattus* was indicative of the first two surveys of both years, which overlaps with their spawning and migration patterns in the North Sea [67].

The seasonal influence was also illustrated by the CAP analyses of COI and MiFish, which showed that sampling moment had the biggest effect on overall benthic species composition, followed by substrate. The significant seasonal influence on species composition is in line with gravity-based turbine foundations monitored in the Belgian North Sea and several structures in the Dutch North Sea [19,21,22,26]. The seasonal effect on species composition was less pronounced in the neighbouring offshore wind farm OWEZ, with very similar species observed across two seasons [11,14]. The lack of temporal differences in the adjacent OWF could be explained by the methodology; the scour protection in OWEZ was monitored by visual identification, mostly through rock collection and some video recordings. By doing so, taxa driving the temporal variation might be excluded from analyses. In the MiFish dataset, which consists mostly of vertebrates, substrate (in combination with sampling moment) had a significant effect on species composition. The influence of substrate on vertebrate species composition is in line with observations made in the neighbouring OWF PAWF, where fish species composition changed over seasons and differed between hard- and soft substrate [12].

Contrary to species composition, the inferred food webs did not differ significantly between sampling moments, although the food web complexity seemed to decline over time for both substrates. The observed decrease could be due to methodological differences, similar to that observed in species richness. The invertebrate species richness observed in February and June 2024 surveys was likely negatively affected by pooling replicates prior to indexing, which on its turn could have affected the Connectance Index and Neighbour Connectivity, as both metrics are calculated from the number of possible and realized links between nodes. During the second year of sampling with consistent pooling methods, food web indicators were more similar between sampling moments and between substrates. Even though species composition is seasonally affected, the overall food web parameters might remain similar across seasons. The inferred food web metrics can be compared to those observed in a Belgian OWF, where the observed Connectance Index (CI) was similar after 3 years of commissioning (CI = 0.151), but the observed Neighbour Connectivity (NC) was much higher (NC = 18.70) [33]. A higher NC indicates a more complex and robust food web, as the average number of interactions increases [68]. The much higher NC could originate from a more complex food web, but could also be affected by the inclusion of more taxonomic groups (e.g. detritus, sea birds) and the more extensive reconstruction of the prey-predator matrix. Compared to other eDNA studies, the Connectance Index was similar to that observed on sandy seabed near the French coast (CI = 0.08), but the reported Neighbour Connectivity was again much higher (NC = 9.3 ± 0.81) [34]. The higher Neighbour Connectivity could be a result of a more elaborate and inclusive sampling scheme (various water depths, inclusion of sediment DNA, more diverse metabarcoding), yielding more complex food webs. Similar additional metabarcoding of the collected Hollandse Kust Noord eDNA samples, targeting broader Tree of Life groups (e.g. algae/bacteria) could provide a more holistic view on food webs inside Hollandse Kust Noord than the current inferred food webs based solely on (in)vertebrates.

The limited effect of substrate on species richness and inferred food webs was also observed across the three sandy seabed locations. While it was expected that the lack of bottom disturbances would allow the sandy seabed inside the OWF to develop a more complex food web, the species richness and corresponding food web indicators were highly similar to the sandy seabed near, and even sandy seabed outside the OWF. Restriction of bottom disturbing fisheries has been shown to increase species richness, but it can take multiple years before the effects become apparent [10,15]. Potentially, ‘Sand inside’ is currently still in an early developmental phase with only two to three years between OWF installation and eDNA sampling, and it might take several years before the community has fully recovered. Alternatively, bottom disturbing activities are potentially less present around the OWF than expected, making a comparison of secondary effects difficult. According to Global Fishing Watch, fishing intensity during the monitoring period was higher around the OWF (including ‘Sand near’) than between the OWF and the shore (including ‘Sand outside’), but relatively moderate in both locations [69]. Continued monitoring of the present locations, in combination with a defined measure of bottom disturbing activities, could aid future research in a definitive insight in potential secondary effects of the Hollandse Kust Noord OWF.

All topologically central taxa detected were fish or mammals; as they are placed high in the food chain, their removal from the inferred food web has a significant effect on links at lower trophic levels. The two most common topologically central taxa were *Merlangius merlangus* and *Limanda limanda*, which are both commercially important, but show different life-history characteristics and morphology. *Merlangius merlangus* is a cod-like benthopelagic fish, where *L. limanda* is a flatfish, whose morphology has been optimised for camouflage in sandy seabeds. Both species are commonly detected in and around OWFs, where *M. merlangus* is often associated with hard structures [70,71]. Surprisingly, *L. limanda* was identified as topologically central species for scour protection as well as sandy seabed, despite its morphology and optimisation for soft substrate [71]. Fine scale acoustic tracking and stomach content analyses of a similar flatfish, *Pleuronectes platessa*, in a Belgian OWF have shown that the species uses the scour protection to forage, due to higher food availability [72]. As diet preferences are similar between *P. platessa* and *L. limanda*, the latter might also use the scour protection as foraging site, explaining its repeated detection and identification as topologically central species on scour protection [73].

The present study detected 137 species using eDNA in and near a recently constructed Dutch OWF, but several species that were expected to occur in the area were not detected. The missing species primarily concern crustaceans (e.g. *Cancer pagurus* (edible crab) and *Necora puber* (velvet crab)), which were abundant in other Dutch and Belgian OWFs, and anemones, which were also visually abundant during ROV inspections of scour protections [11,18,74,75]. The lack of these species detections could be due to the various shedding rates of animals, where ‘hard’ animals (e.g. crustaceans) shed less eDNA than ‘soft’ animals (e.g. annelids) [76]. Another explanation could be the primer bias present in each primer set, where some animal (groups) are less efficiently amplified than others (e.g. anemones) [77]. This primer bias can be mitigated by using additional primer sets, either universal or species-specific, or by sequencing all eDNA present in a water sample, so called eDNA metagenomics [78]. Despite the lack of certain species, the eDNA approach detected 137 species in and around a Dutch OWF, showing high spatial accuracy, broad taxonomic range and the potential for additional analyses on collected samples, thereby emphasizing its efficiency and versatility in marine ecosystems.

The scour protection did not show a more diverse species composition or more complex food web than the surrounding sandy seabed, but the hard substrate increased the species diversity of the OWF area as a whole. The 69 turbines present in the Hollandse Kust Noord OWF, and their corresponding scour protection, provide a significant amount of hard substrate, which enriches local diversity through artificial reef effects. With hundreds to thousands of offshore wind turbines to be constructed in the Dutch North Sea and adjacent waters in the coming decades, OWFs will significantly alter local biodiversity on a large scale. The combined effects of all OWFs and turbines, including the secondary effects regarding bottom-rest, could significantly enrich species composition and biodiversity throughout the North Sea, given adequate management regarding bottom-disturbing activities and decommissioning.

## Conclusion

The hard substrate provided by the scour protection in offshore wind farms affects local species composition and attracts several hard substrate associated species. The sampling moment had a significant effect on the species composition of the benthic community, but not on the inferred food web parameters. Environmental DNA has successfully been used as stand-alone monitoring technique; frequent and prolonged eDNA sampling are essential to capture the complete biodiversity of any ecosystem, as sampling moment and developmental stage have significant effects on the species composition.

## Author contributions

Conceptualization: DvB, RO, RN; Data curation: DvB; Formal analysis: DvB, NW, RN; Funding acquisition: RN; Investigation: DvB, NW, RO, RN; Methodology: DvB, NW, RN; Resources: RO, RN; Supervision: DvB, RN; Validation: DvB, RN; Visualization: DvB; Writing – original draft: DvB, NW, RO, RN; Writing – review & editing: DvB, NW, RO, RN.

## Acknowledgements

We thank the owner-operator of Hollandse Kust Noord, CrossWind, for their cooperation and provision of survey vessels. In addition, we thank colleagues from The Rich North Sea and Marine Animal Ecology for their assistance during fieldwork and valuable feedback on the manuscript. We thank all other BeWild consortium members, notably colleagues from Fugro, for their support in the project.

## Funding

This work was supported by the Netherlands Enterprise Agency (RVO) under a Mission-driven Research, Development, and Innovation (MOOI) subsidy scheme (grant number: MOOI622008)

## Notes

https://doi.org/10.5281/zenodo.24979883

https://www.ebi.ac.uk/ena/browser/view/ERP204063

### Competing Interest Statement

The authors have declared no competing interest.

